# ABRomicsKG: integrating multimodal antibiotic resistance data across time, space, and One Health reservoirs

**DOI:** 10.64898/2026.12.02.770900

**Authors:** Brieuc Quemeneur, Bérénice Batut, Audrey Bihouée, Samuel Chaffron, Hélène Chiapello, Juliette Hayer, Pierre Larmande, Claudine Médigue, Magalie Weber, Hervé Ménager, Alban Gaignard

## Abstract

Antimicrobial resistance is a major global health threat whose surveillance, under the One Health framework, requires integrating heterogeneous data across human, animal, and environmental reservoirs. However, the bioinformatics workflows used to analyse genomic and metagenomic sequences typically produce isolated, tabular outputs that are difficult to compare across samples, time, and environments. Here we present ABRomicsKG, a knowledge graph designed to represent multimodal data following the FAIR principles. We first collectively conducted a review of existing ontologies within a working group of biologists, bioinformaticians, and knowledge-graph experts, and selected a relevant subset meeting community needs. The resulting model is observation-centric and integrates both temporal and spatial dimensions. It captures the results of genomic and metagenomic analyses including quality control, taxonomic assignment, resistance-gene prediction, and supports reasoning over established ontologies. To validate the model, we selected three use cases covering several applications of the One Health approach (*Acinetobacter baumannii*, ESBL-producing *Escherichia coli*, and aquatic microbiomes), and qualitatively evaluated its capability to answer six biologist-defined competency questions through concrete SPARQL queries. These queries retrieve resistance genes within a given time frame or geographic area, filter predictions by quality, identify genes shared between human and animal samples, and exploit the ARO hierarchy to infer antibiotic classes likely to be ineffective. All data, source code, and a web demonstrator are openly available, providing a reusable foundation for interoperable data integration across the One Health continuum.

**Author summary:** Antibiotics are losing their effectiveness as bacteria become resistant to them, and this resistance can spread between people, animals, and the environment. To track it, scientists sequence the DNA of bacteria, or of whole microbial communities found in samples such as water, and use databases and algorithms to detect resistance genes. But these analyses usually produce isolated tables of results that are hard for other scientists to combine and reuse.

We present ABRomicsKG, a way of organizing antimicrobial-resistance data as an interoperable and reusable “knowledge graph”. We reused established, community-agreed vocabularies, selected together with biologists, so that our data can be linked with other public resources. Our approach records not only which resistance genes are found, but also where and when each sample was collected and how reliable each result is. We built the graph from 110 real samples: bacteria isolated from humans, animals, and the environment, and microbial communities from lake, river, and sea water. We show that the resulting graph can answer practical questions from biologists, such as *“which resistance genes were detected in a given region or time period?”* or *“which genes are found in both human and animal samples?”*, laying an open, reusable foundation for monitoring antimicrobial resistance.

## Introduction

Antimicrobial Resistance (AMR) is a growing global health threat that undermines the effectiveness of antibiotics in human medicine, veterinary care, and the food supply chain [1]. Indeed, the extensive use of antimicrobials exerts selective pressure on bacterial populations, thereby accelerating the emergence of resistant strains and complicating the treatment of common infections. More broadly, microorganisms have developed complex resistance mechanisms over time in response to biological and environmental pressures. The One Health approach recognizes that human, animal, and environmental health are interconnected, and addressing the dynamics of AMR requires collaboration across these three domains [2]. Consequently, tackling research and surveillance challenges in AMR requires the integration of diverse sources of knowledge and data. Such integration is essential to answer key scientific questions, such as: *“Which antibiotic resistance genes are most prevalent in a specific geographical region of interest?”*

In collaboration with a broad interdisciplinary consortium, the Institut Français de Bioinformatique (IFB) and the Institut Pasteur are coordinating the development of ABRomics^1^, a national platform designed to collect, analyse and share multi-modal data on AMR as part of the One Health approach. ABRomics eases the monitoring of the spread of antibiotic resistance genes (ARGs) in various types of environments. The ABRomics analysis platform enables users to upload bacterial genomic sequences with a comprehensive set of metadata on the biological samples (type, location, context of their acquisition, etc.). Then standardized bioinformatics workflows allow to detect the AMR and the virulence genes present in the biological sample. Once the analysis is complete, an online report summarizes the sample metadata and the results from each step of the workflow. However, these reports remain siloed and tabular, limiting their reuse; making AMR data FAIR (Findable, Accessible, Interoperable, Reusable) and semantically integrated across the One Health continuum requires a shared, machine-actionable representation of samples and their measurements the challenge this work addresses.

The open science movement building on the recent adoption of the FAIR principles [3] has driven the creation of public, interoperable knowledge graphs (KG) in the life sciences [4, 5], thereby enabling data scientists to query and integrate large, diverse, and decentralized knowledge repositories. A key benefit of these public knowledge graphs is that they promote data standardization and the reuse of shared schemas and ontologies-formal representations of knowledge within a domain that define concepts, relationships, and logical rules thereby enabling interoperability across datasets and applications. Ontologies provide a shared vocabulary and semantic framework to integrate and standardize data from diverse sources (e.g., clinical, environmental, veterinary, food). Some of them can be domain-specific, such as AgrO [6], the Agronomic Ontology which describes the practices, techniques, and agronomic variables used in agronomy, or ARO [7], the Antibiotic Resistance Ontology, aiming to cover the field of AMR. Other ontologies may be more generic and reusable across a wide range of use cases. For instance, the Sensor, Observation, Sample, and Actuator ontology (SOSA) [8] was first introduced to facilitate the exchanges of data within a sensor network. It provides a structured vocabulary for representing measures performed by sensors on specific objects of interest. SOSA is generic enough to be used in different domains and has been proven useful in geosciences [9], environment [10] and food science [11].

In ontology and knowledge engineering, competency questions are scientific questions of interest that serve as reference scenarios to guide the design of ontologies and knowledge graphs. These questions also help assess how relevant ontologies are for addressing user needs, by implementing them as knowledge graph queries [12]. In the field of microbiology, many semantic resources have been developed to answer community specific competency questions around their subdomain of expertise such as MetagenomicKG [13] for metagenomics samples and MiKG4MD [14] for gut disease prediction. In parallel, other initiatives like KG Microbe [15] aggregate these knowledge graphs, while other tools like PheKnowLator [16] provide an automation framework to build KG. Even though these tools represent a great stepping stone toward increasing the adoption of the FAIR principles in microbiology, the heterogeneous nature of the data still calls for input from semantic web experts, which slows down KG adoption. Lowering this barrier to entry requires an intuitive, lightweight graph schema that reflects experimental data and analysis workflows while addressing competency questions formulated by biologists.

In this work our objective is to propose a reusable, standards-based knowledge model that integrates multimodal AMR data across the One Health continuum, making it FAIR and directly comparable across samples, time points, and geographical locations. This knowledge model is particularly relevant for large-scale surveillance platforms, where the diversity of biological samples, metadata, and bioinformatics analyses makes data integration especially challenging.

Our main contributions are:

- a collective, criteria-based methodology for surveying and selecting existing ontologies relevant to AMR and One Health data;
- an observation-centric knowledge model that reuses well-adopted World Wide Web Consortium (W3C^3^) standards and community ontologies to capture bioinformatics measurements, their associated quality metrics, and their spatial and temporal context;
- an open implementation that converts ABRomics genomic and metagenomic analysis reports into Resource Description Framework (RDF) files, served through a SPARQL endpoint and a dedicated web application and API;
- a validation on 110 real genomic and metagenomic samples spanning three One Health use cases, in which biologist-defined competency questions are answered with concrete SPARQL queries.

The remainder of this article is organized as follows. Section 1 introduces the biological questions and the three use cases that drive our design. Section 2 describes our collective ontology-selection methodology and the construction and querying of the knowledge graph. Section 3 presents the selected ontologies, the resulting knowledge model, its content, and its evaluation against the competency questions. Finally, the Discussion and Conclusion sections position our work with respect to related approaches and outline perspectives for AMR monitoring within One Health.

### 1 Competency questions and motivating use cases

We first asked domain experts to define competency questions on AMR across animal, environmental and human reservoirs. These CQs are biological questions used to assess the extent to which the knowledge graph meets the needs of the research community working in the field of AMR, whether they are microbiologists, clinicians and hospital researchers or those working in National Reference Centres (NRCs).

#### Competency questions

Based on the feedback from the AMR experts who were consulted, we have identified the following competency questions to tackle the challenges associated with AMR and the integration of data within the ‘One Health’ approach.

- CQ1: *For a specific biological sample, what are the ARGs?*
- CQ2: *Which ARGs are circulating during a specific time frame, regardless of geographical regions and reservoirs?*
- CQ3: *Given a specific metric (e.g., confidence score, quality metric, etc..), what are the 10-most represented ARGs in our microbiome dataset?*
- CQ4: *Which ARGs are present in a specific geographic region of interest?*
- CQ5: *Which ARGs are shared between samples of human and animal origin?*
- CQ6: *Which antibiotics are likely to be ineffective given the detected ARGs in a sample?*

Each of these competency questions is helpful in different scenarios depending on the research topic biologists investigate. Therefore, we identified a set of three different research use cases in which our competency questions could help the investigation process.

#### Use Case 1: One Health analysis of the dissemination of ARGs in *Acinetobacter baumannii*

This use case (UC1), led by *Acinetobacter baumannii* (*Ab*) experts of the ABRomics consortium, aims to study the dynamics of the emergence, transmission and dissemination of *Ab* across the animal, environmental and clinical reservoirs. Indeed, resistance to antibiotics in *Ab* is an evolutionary process driven both by chromosomal recombination events, possibly resulting from transformation and by Mobile Genetic Elements (MGEs) carrying ARGs. In a first approach, we used some of the available data from a study which aims to understand, in two phylogenetically distant bacterial species, including Ab, the impact of natural transformation and other processes on the acquisition of novel genes [17]. A subset of 84 *Ab* strains from human, animal and environmental origins were selected according to the existence of provenance metadata (e.g. city, sample type, sample source). Combining the results generated by ABRomics’ genomic workflows with the ontologies in our data model enables us to assess the relevance of the proposed KG using questions CQ1, CQ2, CQ3, and CQ4.

#### Use Case 2: Analysis of the beta-lactamase producing *Escherichia coli* propagation in Chilean livestock farms

The biological mechanisms involved in the circulation of bacteria remain unknown especially in the animal compartment. Thus, to complement the questions raised in UC1, we tackle another scenario involving several farms of Central Chile (UC2). Since many studies have demonstrated the spread of Extended-Spectrum Beta-Lactamase producing *Escherichia coli* (ESBL-producing *E. coli*) among livestock, dogs, and wildlife in this region, we chose to reuse the 19 whole genome datasets of ESBL-producing *E. coli* collected by Hayer et al [18]. These sequences were processed by the ABRomics genomic workflow and converted into a knowledge graph following our knowledge model. UC2 allows to assess the relevance of the proposed knowledge model when it comes to answer competency questions in the context of the animal compartment. In the case of the spread of ESBL-producing *E. coli*, the relevant competency questions focus on identifying the resistance mechanisms of bacterial strains and on utilizing external data sources to further investigate these resistance mechanisms (CQ6).

#### Use Case 3: Dissemination and dynamics of ARGs across biomes: the example of aquatic habitats

The dissemination of ARGs from environmental and commensal reservoirs to pathogens has been accelerated by human and agricultural antibiotic use, with horizontal gene transfer (HGT) mechanisms like conjugation, transformation, and transduction playing key roles. The global resistome, which includes ARGs found in diverse ecosystems, has been identified as a critical source for the development of resistance in clinical settings, and its extent has been revealed through metagenomic studies [19]. Monitoring and controlling the dissemination of antibiotic resistance requires understanding these mechanisms and reservoirs, and metagenomic analyses are essential to identify the structure and drivers of ARG fluxes across microbial habitats. This use case (UC3) addresses the fluxes of ARGs across biomes, using aquatic habitats as an example.

Generalist microbial species can act as bridges across ecological boundaries, facilitating gene flow among disparate habitats [20]. To illustrate the detection of these gene fluxes across habitats, public metagenomes from distinct biomes (lake, river, sea) located in a specific region (Lake Victoria, rivers in Southeast Asia) were processed through one of the ABRomics standardized metagenomic workflows^2^. Integrating the results in the ABRomics domain-specific KG enabled the representation of complex metadata, including sample provenance, environmental conditions, and geographical context to detect cross-biome ARG fluxes, and thus allowed us to identify ARGs shared across biomes (CQ1 and CQ4). Furthermore, because these environmental metagenomes coexist in the KG with the clinical isolate data integrated for UC1 and UC2, this use case also illustrates how the knowledge graph can provide insights for monitoring the circulation of ARGs between environmental and clinical biomes, a key requirement of One Health surveillance.

Such metagenomics meta-analyses illustrate the importance of multi-modal data integration via dedicated knowledge graphs for addressing global microbial connectivity and the spread of microbial resistance.

#### Links between competency questions and use cases

One Health projects require the precise description of biological samples. For all use cases, our consortium identify the collection of an accurate sampling location and date as crucial sample metadata. For instance, for use case UC1, temporal and geographical analysis of resistance genes found in samples is key to detect the emergence of an outbreak. Moreover, it is essential to clearly identify the biological origin of these samples, which may come from an animal, a plant, or from soil, water, or air samples (UC2, UC3). Finally, it is necessary to specify the environmental conditions associated with each sample. Competency Questions CQ1, CQ2, and CQ4 illustrate all these needs which are common to all use cases.

Also, monitoring both infections and the acquisition of antibiotic resistance in time and space is of particular interest for AMR in hospitals (UC1). In addition, AMR data must be filtered by sequence quality to reliably highlight the most represented ARGs (CQ4). Because predictions vary in confidence, this filtering relies on a quality metric measured by the analysis workflow typically the percentage of identity between the predicted gene and its reference, or the coverage of the alignment so that only high-quality gene predictions are retained.

When studying the spread of ARGs in natural environments, it is necessary to be able to represent the different biological compartments (CQ5) as well as the circulation of genetic elements between humans and their domestic or livestock animals (UC2).

Finally, data from One Health projects must be sufficiently interoperable to benefit from data available in public knowledge bases accessible and queryable online (CQ6). This is the case, for example, for molecules used in antibiotic treatments in an agricultural context (UC3). In addition, resources specific to antibiotic resistance, such as ARO [21], are useful for leveraging state-of-the-art knowledge on antibiotic class hierarchies as well as the genes associated with antibiotic resistance (CQ6).

### 2 Materials and methods

Many ontologies have been proposed to describe Life Science data and facilitate their access and exchange. One Health-relevant ontologies have different levels of granularity, from the narrow chemical nomenclature provided by the ChEBI [22] ontology to the wide biological process and gene function vocabulary provided by the Gene Ontology (GO) [23]. To cover the broad domain of One Health research, multiple ontologies, with different scopes must be (i) combined to define a common community-agreed schema, and (ii) used with large-scale data collections to feed a knowledge base.

#### A collective selection of relevant ontologies

Selecting relevant ontologies is a delicate process requiring the awareness of the final use of the data as well as a good understanding of the quality of each reused ontology [24]. Here we describe the methodology we adopted to select the relevant subset of ontologies to meet the data representation and exchange needs/requirements for all use cases.

There are many ways to assess and compare the suitability of ontologies to describe data, and numerous criteria are discussed in the literature (Table 1). As Hlomani et al [25] highlighted in their review, ontologies can be compared through different perspectives to evaluate the relevance of an ontology, such as its quality, its maturity or its adoption. For instance, the perspective proposed by Burton-Jones et al [26] is a selection of criteria often used to compare the quality of ontologies. This perspective has been subsequently refined by Gómez-Pérez et al [27] with other criteria, such as the ontology term’s correctness. The authors also pointed out that each criterion relies on an approximation of reality, which is also challenging to measure, making the comparison of ontologies even more complex. For instance, some ontologies define very general concepts rather than specific terms in order to be suitable for a wide range of use cases. Some might argue that the lack of precision of the terms used makes the ontology less relevant, but for some use cases, it actually makes it more effective. For instance, the SOSA ontology is an ontology for describing sensors and their observations, the actuators and involved procedures, as well as the studied features of interest and the observed properties. It is able to support a wide range of applications and use cases and became a W3C^3^ standard.

**Table 1.** Criteria commonly used to compare ontologies. Most of these criteria cannot be measured objectively. Furthermore, because ontologies are designed for different use cases, many criteria can only be meaningfully evaluated within the context of a specific application.

| **Criterion** | **Description** | **Reference** |
|---|---|---|
| Accuracy | Agreement between the ontology and expert knowledge of the domain. | [25] |
| Adaptability | Ability to be used, specialized, and extended in different contexts without disrupting ex-isting knowledge. | [28] |
| Clarity | Effectiveness with which the ontology com-municates the intended meaning of its terms. | [29] |
| Cohesion | Degree of semantic and conceptual related-ness among ontology elements. | [30] |
| Completeness | Extent to which the ontology covers the target domain and supports the intended competency questions. | [31] |
| Computational effi-ciency | Efficiency with which software tools and reasoners can process the ontology. | [25] |
| Conciseness | Absence of unnecessary or redundant ontol-ogy elements. | [31] |
| Consistency | Absence of logical contradictions within the ontology. | [31] |
| Extensibility | Ease with which new concepts and relation-ships can be added while preserving existing knowledge. | [29] |
| Reusability | Potential for reuse across applications, do-mains, and systems. | [29] |

Assessing the actual reuse of life-science ontologies remains difficult. Commonly used proxies, such as repository page views [32] or citation counts of the reference paper, do not necessarily reflect how widely ontology terms are instantiated in databases and knowledge graphs. Systematic analyses have so far focused on term reuse between ontologies, which remains limited [33], while observing how ontologies are actually used in data requires large-scale empirical analyses of knowledge graphs, whose results vary across knowledge domains [34]

Comparing domain-specific ontologies is challenging due to the difficulty to objectively evaluate the criteria summarized in Table 1. In this paper we rely on experts from various domains to assess the relevance of ontologies based on several use cases dealing with the community of microorganisms like *Acinetobacter baumannii*,

ESBL-producing *E. coli* found in a specific environment. First, we reviewed state-of-the-art ontologies in the fields of antibiotic resistance, omics, environment and food, in order to model the domain knowledge required to fit most of the One Health use cases. The ontology selection was performed by searching in Bioportal [32], the repository of biomedical ontologies of the National Center for Biomedical Ontologies (NCBO) and Ontology Lookup Service [35] hosted by EMBL-EBI, the European Bioinformatics Institute. To facilitate the evaluation process by experts in each domain, we have created a predefined evaluation form containing a simplified version of all our criteria (Table 2).

**Table 2.** Criteria used to compare the different ontologies relevant in the context of AMR/One Health data. Each criterion is associated with one or more criteria often used in the bibliography to compare ontologies

| **Field** | **Criterion** | **Description** |
|---|---|---|
| Domain |  | omics / clinical / environmental / food |
| Scope | Completeness | used to estimate the completeness and the coverage of the ontology |
| Number of classes | Completeness | reflects the ontology’s potential contribution to the KG, an higher number of classes allows better node labeling |
| Number of properties | Completeness | reflects the ontology’s potential contribution to the KG, an higher number of properties gives a more expressive relationships between the nodes |
| Reference paper | Maturity | an ontology having a reference pa-per is a sign of maturity as it has been reviewed by peers authors |
| Last release date | Maturity | an ontology that has been released recently is probably more up to date with the new standards |
| Is maintained | Maturity | an ontology actively maintained is likely to grow and become a reference in its domain |
| Is a standard | Maturity, Quality | marker of maturity, a guarantee of quality |
| Aim | Cohesion, Accuracy | allow to estimate the alignment of the ontology to the competency questions |
| Expressiveness | Clarity | an ontology with an high expres-siveness has many terms that match exactly those needed for the competency question |
| Interoperability | Clarity, Adaptability, Accuracy | a very interoperable ontology has its terms reused in other ontolo-gies or it allows two ontologies to be used together. An interoper-able ontology is an indication of clarity, has good adaptability and a fine-grain terminology |

We then organized a working group composed of biologists, bioinformaticians, and knowledge graph experts. Between May 2024 and April 2025, we set up three short sessions to collectively perform the survey in which small teams of 2 to 4 people reviewed, in parallel, the pre-selected ontologies. When assembling the teams, we prioritized a good balance between computer-science skills and domain expertise. In total we explored 27 different ontologies (Tables 3, 4, 5, 6).

During the workshops, the ontologies were assigned based on the participants’ areas of expertise. Each team searched the web, and ontologies registries (BioPortal and OLS) using queries guided by its own domain of expertise, namely environment, biomedicine, omics and molecular data. Each team was required to complete the provided criteria table (Table 2) and present their findings at the end of each session, during which we discussed the overall relevance of the ontologies. Candidate ontologies were retained when they (i) covered at least one of the target use cases, (ii) were available in BioPortal or OLS, and (iii) showed evidence of reuse beyond their original developers. Ontologies were excluded when they were no longer maintained (last release in 2021 or earlier), still in a pre-release status, too narrow (e.g. designed for a single organism or resource) or too generic (e.g. lacking terms at the granularity required by the use cases), or when the source ontology was preferable to an application ontology aggregating it. At the end of the last session, we standardized the responses provided by the various teams. The resulting list of retained ontologies constituted the basis for the design of the knowledge model.

#### Creation and query of the Knowledge Graph

The standard workflows used to analyse data on antibiotic resistance rely on gene detection by similarity search of the biological sequences against the resistance genes stored in reference databases. These workflows output a list of detected genes in a tabular format. We converted them into RDF graphs, in line with W3C semantic web standards and respecting our KG model using Python scripts^4^. We host the resulting RDF data with a GraphDB server (version 11.3) with a SPARQL endpoint allowing the querying of the KG content with SPARQL queries. Some sample demonstration queries are presented in the Results section.

### 3 Results

#### Relevant ontologies

Based on the selection criteria outlined in the previous section, a set of candidate ontologies was first identified by searching BioPortal and the Ontology Lookup Service, complemented by suggestions from the experts of our working group. These experts then collectively assessed the relevance of each candidate for reuse. Supplementary tables S1, S2, S3 and S4 list the ontologies examined and present the results of this evaluation based on several criteria, including domain coverage, size, curation status, maturity, expressiveness and relevance, as well as potential for reuse and interoperability.

In all use cases, communities need a good and sufficient level of granularity to indicate with precision the origin of a biological sample as well as the measurements performed by scientific instruments or computational workflows. The provenance ontology (PROV) [36] and the Semanticscience Integrated Ontology (SIO) [37] are relevant prospects, supplemented by SOSA for the scientific measurements. Indeed, although SOSA includes a sample concept, it is not directly linked to observation results. Using PROV in combination with SIO will allow us to trace the origin of the biological sample.

However, these domain-agnostic ontologies lack biomedical terms such as the tissue present in a biological sample. The National Cancer Institute Thesaurus (NCIT)^5^ fills this gap perfectly as it contains thousands of precise human anatomical structures. In addition, further anatomical structures can be added using the Uber Anatomy Ontology (UBERON) [38]. This ontology provides access to animal organs which are not included in NCIT, even though this vocabulary is essential to study pathogen transmission between humans and animals. Although not currently used in our knowledge model, the Human Phenotype Ontology (HPO) [39] and MONDO Disease Ontology [40] could serve to annotate the data with bacterial strain resistance phenotype regarding a given antibiotic. For environmental context, we selected the Environmental Ontology (ENVO) [41] to describe the biological provenance of the samples. ENVO enables the precise identification of the biome or environmental source from which a sample originates. We have also considered FOODON [42] from a forward-looking perspective in relation to food safety issues. While other ontologies such as the Ontology of Host-Microbe Interactions (OHMI) [43] and the Biological and Environmental Research Ontology (BERO)^6^ were initially considered due to their broader scope, they both appear to lack active maintenance. In the case of BERO, its composite nature, resulting from the integration of multiple ontologies, poses challenges for its long-term sustainability.

The methods commonly used to analyze biological samples rely on various types of sequencing techniques. In genomic analysis, sequences usually originate from a single bacterial strain isolated and cultured in the laboratory. However, metagenomic analysis of environmental samples are far more complex, as sequences originate from different bacterial species and strains coexisting in a given sample. A unified knowledge model should therefore be able handle both scenarios, that is samples representing a single strain and samples containing multiple strains. It should also leverage domain knowledge, such as the Antibiotic Resistance Ontology (ARO [21]), which catalogs a vast number of antibiotic resistance terms. ARO is particularly valuable in epidemiological studies and for tracking the spread of antibiotic resistance genes. For example, detected genes can be linked to specific ARO resistance determinants, which is essential for drawing conclusions about whether the bacteria may be resistant to particular antibiotics.

#### Knowledge model

The monitoring and surveillance of antibiotic resistance through genomic sequencing typically rely on the collection and integration of multiple datasets, including extensive metadata. This involves not only a precise characterization of collected samples and their provenance, but also a rigorous description of the measurements performed and the biological objectives they serve. To address this need, we have selected a set of ontologies, both generic and domain-specific, targeting biology and biodiversity, to maximize the applicability of our approach across diverse scenarios within the “One Health” framework. Provenance information for both samples and measurements is captured using the PROV ontology, which is essential for the interpretation of numerical results and for situating samples within their biological, geographical, and temporal contexts. PROV is further supplemented by the SOSA ontology, which enables the detailed representation of measurement targets (feature of interest), results, as well as the measurement procedure and the instruments used. The SIO ontology allows the interlinking of biological samples and their associated measurements. To support interpretation and exploitation of results by biologists, we also rely on ENVO to describe environmental contexts, and on NCIT and UBERON to represent human and animal anatomical entities. Within all use cases, we additionally incorporate ARO to capture terminology specific to AMR. Fig 1 presents the knowledge model resulting from our analysis of the state-of-the-art and the use cases proposed. The knowledge model is centred on two key concepts, the biological sample and the observations resulting from bioinformatics analysis.

**Fig 1.**
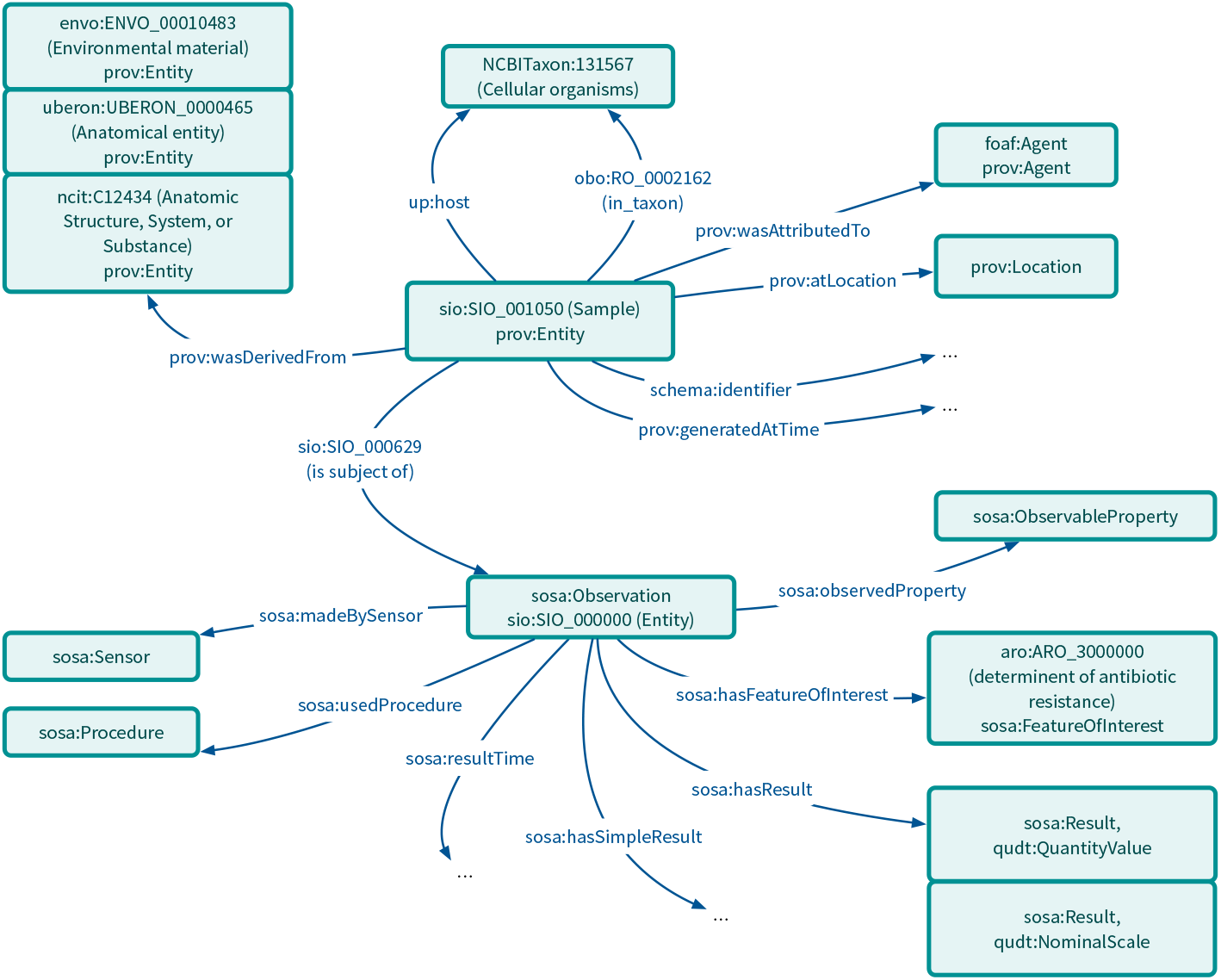
Instantiation model of the knowledge graph. Green boxes represent the class type of the element linked by the property (represented as an arrow). Elements marked as “…” are RDF literals used to encode simple data types such as string values, dates, or numeric values.

A biological sample is represented as an instance of both the class sio:Sample and the class prov:Entity. Defining samples as a prov:Entity allows the PROV properties to be used to describe the provenance of the samples. An identifier is assigned to the sample using the property schema:identifier, and the date of collection is recorded with prov:generatedAtTime. Additional provenance information can be associated with the sample, such as its geographic region (prov:atLocation) or the person or organization responsible for the collection (prov:wasAttributedTo). The biological nature of the sample is specified using prov:wasDerivedFrom. When more detailed information is available, the host can be linked through the up:host property (UniProt), and the species present in the sample can be associated using RO:in_taxon.

The second key concept of the model is the observations resulting from bioinformatics analysis. To this end, we use the Observation class from the SOSA ontology. The object of observation is identified by the property sosa:hasFeatureOfInterest, which, in the context of studying ARGs, may correspond to a specific gene from the ARO ontology. Each observation is linked to a biological sample through the property sio:is_subject_of. The measured dimension is specified using sosa:observedProperty; for instance, this may correspond to the percentage of identity with a reference antibiotic resistance gene (CQ3). Multi-modal observations can be associated with a single sample, with the different modalities defined by distinct instances of the sosa:ObservableProperty class. Observation results are linked through sosa:hasSimpleResult, or via sosa:hasResult in the case of quantitative measurements with standardized measurement units (QUDT ontology)^8^. The temporal dimension of the measurements is captured using sosa:resultTime. Additional information may also be associated with observations, such as the measurement instrument (sosa:Sensor) or a data production/analysis pipeline (sosa:Procedure).

The following paragraph describes a cohesive scenario, extracted from the proposed knowledge graph (available as supplementary material in Fig 9), and based on this knowledge model. For example, sample ABRA002183 (sio:001050, prov:Entity) is a sample of animal origin (sio:000068), derived from faeces (prov:wasDerivedFrom, MeSH D004528), collected in Poland (prov:atLocation, Wikidata Q36) in 2015 (prov:generatedAtTime), and containing *Acinetobacter baumannii* (RO:0002162, NCBITaxon:470) isolated from its host (up:host, NCBITaxon:8928). The genome of this isolate was analysed with the ABRomics genomic workflow (sosa:Procedure).

This analysis produced an observation (sosa:Observation) made with the Illumina NextSeq 2000 (sosa:madeBySensor). The sample and the observation are linked in both directions: the sample is the subject of the observation (sio:000629, *is subject of*), and the observation is about the sample (sio:000332, *is about*). The feature of interest of this observation is the gene OXA-429 (sosa:hasFeatureOfInterest), typed both as a gene (NCIT C16612) and as the corresponding ARO class (ARO:3003120); its observed property is “Resistance gene” (sosa:observedProperty), and its result is the detection of *bla*_OXA-429_ (sosa:hasSimpleResult).

In the section “Knowledge graph evaluation”, we demonstrate how this model enables: (i) the comparison of different measurements according to sample location, (ii) the monitoring of measurement dynamics over time for specific sample types, and (iii) the exploitation of external knowledge bases to select samples based on different AMR subclasses of the ARO.

#### Knowledge graph content

ABRomics workflows generate an analysis report containing the resistance genes detected in the uploaded genomic sequences, as well as other quality metrics of the results obtained, such as gene coverage and percentage of identity. We uploaded 103 samples of isolated strains (UC1, UC2) to the ABRomics platform and launched the genomic workflows^9,10^ for each of them. Then, we extracted the analysis reports of the 103 samples and converted them to RDF, the W3C standard to represent graph data following the subject, predicate, object pattern^11^. The graph conversion was performed using the Python language. The metadata of each sample has been mapped using the selected ontologies terms (cf. section “Knowledge model”). The ARGs measures have been converted into different SOSA observations following our graph model. To complete the datasets provided by the genomic workflows of the ABRomics platform, we have expanded our dataset with 7 additional samples from the SPIRE dataset [20] (UC3). The publicly available metagenomes of these samples were analysed using the ABRomics metagenomic analysis workflow^2^ and the results were integrated in the knowledge graph using the same graph conversion process as that used for ABRomics’ standard analysis reports.

Fig 2, obtained by querying the knowledge graph, shows the 25 most frequently detected ARGs, grouped by their direct parent class in ARO, with the number of samples carrying each gene split by sample source (human, animal and environmental).

**Fig 2.**
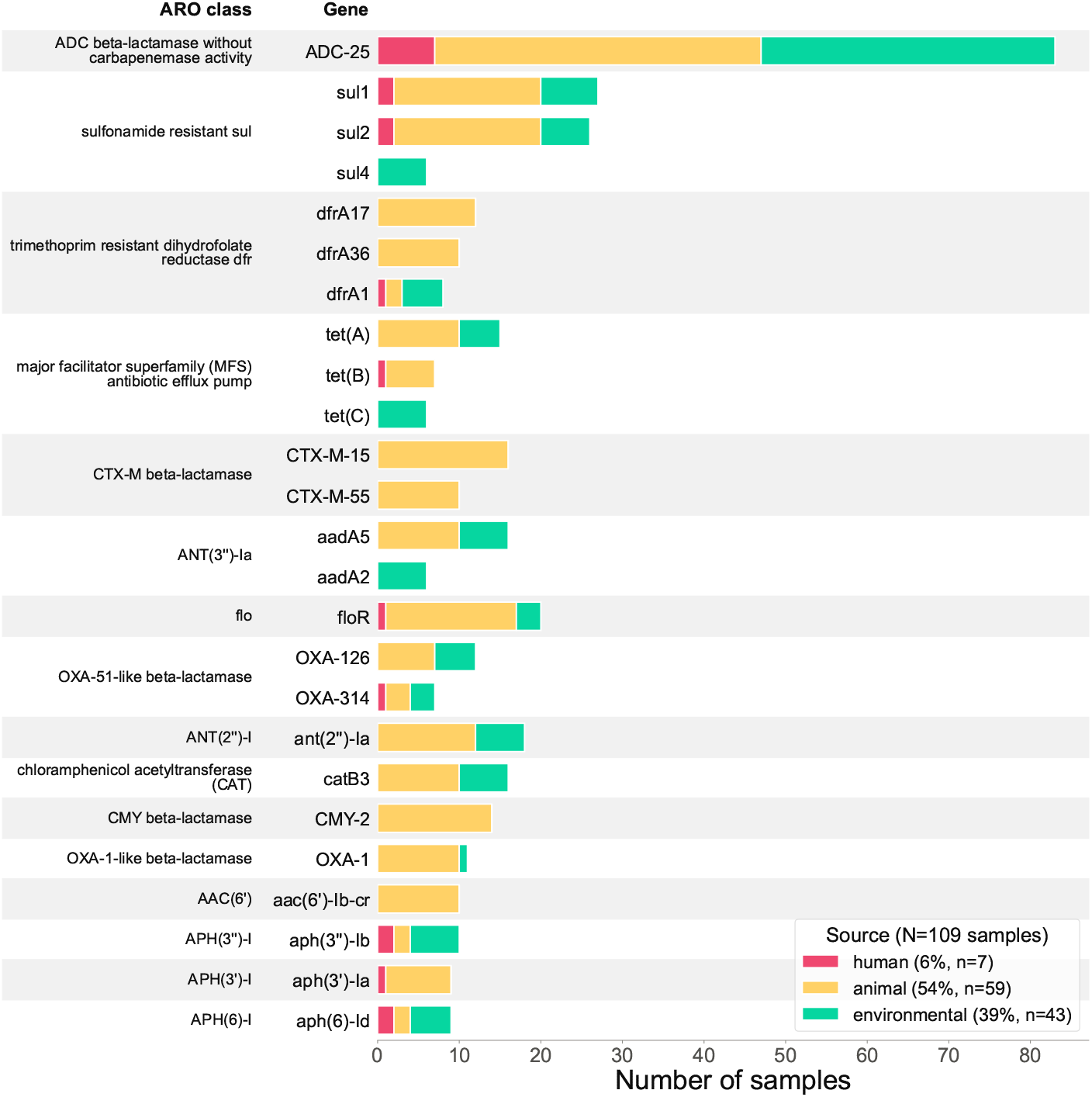
The 25 most frequently detected antimicrobial resistance genes, grouped by ARO class and coloured by sample source. Each horizontal bar shows how many samples carry a given resistance gene. The bar is split by sample source: human (pink), animal (yellow) and environmental (green). Genes are grouped by their direct parent class in the Antibiotic Resistance Ontology (ARO). Because the proposed knowledge graph links each gene detection to its ARO class and to the source of its sample, a single query can show how diverse the resistance genes are and how they are spread across the human, animal and environmental reservoirs.

#### Knowledge graph evaluation

To assess the quality and usefulness of the constructed knowledge graph, we evaluated its ability to answer the competency questions defined for each use case. We compared the results obtained using SPARQL queries with the intended outcomes expressed by these questions. This comparison allows us to determine whether the knowledge graph provides accurate, complete, and relevant information. The evaluation further enables us to identify any gaps, inconsistencies, or limitations, and to assess the overall suitability of the knowledge graph for its intended applications.

SPARQL can be used to query our knowledge graph directly. For each CQ, we created a corresponding SPARQL query with the same identifying number. For instance, Q1 (Fig 3) allows to get all the ARGs present in a given sample. Q1 demonstrates that a given sample can be uniquely identified and retrieved using its ABRomics identifier. The resistance genes detected by the ABRomics genomic workflow are then obtained by querying all observations associated with this sample via the sio:000332 (“is about”) property. Since the workflow generates a variety of observation types corresponding to different measured metrics, the query is refined by restricting the observableProperty to “Resistance gene,” thereby retaining only the relevant observations. The corresponding genes are subsequently retrieved through the sosa:hasFeatureOfInterest relation as well as their respective entries in ARO.

The detailed metadata associated with each sample can be used to limit analyses to specific subsets of interest. For instance, Q2 (Fig 4) illustrates how samples collected during the COVID-19 period (2020–2021) can be selectively retrieved and analysed to produce a list of ARGs identified within this timeframe. Furthermore, the number of occurrences of resistance genes can be calculated, allowing for quantitative assessments of their frequency. Such analyses facilitate the monitoring of temporal trends in resistance gene prevalence and may support the early detection of potential outbreaks.

Data quality is critical for biological interpretation. The proposed knowledge graph model integrates quality metrics generated during the execution of bioinformatics workflow, enabling the filtering of observations. As shown in Q3 (Fig 5), it is possible to filter (line 15) the resistance genes with the highest sequence similarity by setting a minimum threshold. This additional information allows for a more nuanced interpretation of the results, enabling researchers to assess whether detected genes are likely to correspond to active resistance genes, new variants, or potentially inactive forms.

Query Q4 (Fig 6) shows how GeoSPARQL, the geographic extension to the SPARQL language, can be used to process GPS coordinates, dynamically calculate geographic distances (geof:distance function) and define areas of interest such as “all samples located within a 10km area around a given point” (the FILTER clause defined line 11). This is of particular interest in the case of UC3, for which scientists collected multiple samples in the city of Kampala in Uganda.

Q5 (Fig 7) shows that we are able to identify resistance genes both observed in human (?sample_human, line 12) and in animal (?sample_animal, line 17) samples. In addition, we can quantify the number of co-occurrences in these two types of sample. The ranking of the 10 most frequently associated resistance genes suggests similar antibiotic selective pressure on humans and animals.

Finally, Q6 (Fig 8) illustrates how the antibiotic resistance ontology ARO can be exploited to associate potentially ineffective drugs with ARGs detected in biological samples. More precisely, this query first identifies these resistance genes from line 4 to 19. Then, resistance drug classes are retrieved through the whole ARO class hierarchy (rdfs:subClassOf*) while the “confers_resistance_to_drug_class” property allows to get the antibiotic molecules to wich the genes confer resistance. This is particularly useful in UC1 when patients are infected by multi-drug resistant strains.

To facilitate interactive exploration and improve accessibility, we have developed a dedicated web application^12^ that enables users to run these queries and visualize the results in a user-friendly environment. The SPARQL queries defined in section 4 demonstrate the ability of our knowledge graph model to effectively address biological competency questions. The results of our queries show how effective the knowledge graph model is at structuring complex data, particularly for tracking the prevalence of ARGs over time and across geographical areas.

## Discussion

Many related works aim at integrating heterogeneous microbiome data as knowledge graphs to better understand relations between biological concepts and ease the development of predictive approaches.

MetagenomicKG [13] is a knowledge graph aimed at facilitating the integration of multiple databases such as GTDB [44], KEGG [45], and BV-BRC [46]. The resulting graph structure is used to build graph embeddings for identifying sample clusters as well as to train predictive algorithms. Similar to the graph proposed by Islam et al [47], the system is based on Neo4j, which provides built-in network analysis and machine learning algorithms but limits interoperability with public knowledge graphs based on W3C semantic web standards such as RDF (graph data model) and SPARQL (graph querying language). This limits the reusability of the KG within federated queries that combine data from multiple, decentralised data sources. However, MetagenomicKG allows semantic interoperability through the Biolink [48] knowledge model. Biolink provides a unified framework to represent hierarchical concepts and relations involving, for instance, cell components, chemical reactions within living organisms, or clinical observations, with the possibility to refer to reference ontologies such as UBERON for anatomical structures.

Biolink is reused at the core of MicrobiomeKG [49], another knowledge graph which transforms article supplementary tables into graphs to perform network analysis. In our work, we focused on well-adopted W3C standards such as SOSA and PROV-O to develop a biological observation-centric knowledge graph. This also helps in reusing public ontologies and knowledge graphs such as ARO and enabling logical reasoning tasks on antibiotic resistance concepts.

Other works such as the knowledge graphs proposed by Liu et al [14, 50] also leverage W3C standards to represent microbiome knowledge from scientific articles as knowledge graphs. They integrate SNOMED-CT [51], MeSH [52], and UMLS ontologies and allow SPARQL querying so that the proposed KG can be linked to other public knowledge graphs without centralizing the data. Rather than focusing on scientific literature, our work treats experimental data and data analysis results as first-class citizens.

Beyond the reuse of W3C standards (RDF, PROV-O, SOSA) and community ontologies (ARO, ENVO, NCIT, UBERON), we assessed the FAIRness of the data produced by our approach with FAIR-Checker^13^, a tool that automatically evaluates FAIR metrics on the machine-readable metadata of a digital resource. We evaluated a small subset of ABRomicsKG^14^. This subset obtained an overall score of 62.5%^15^. This suggests that interoperability and reusability are largely supported by the semantic model itself, whereas findability and accessibility can still be improved by exposing descriptive metadata (e.g., Schema.org, DCAT, DC-Terms).

To meet the needs of the community, we identified and evaluated a wide range of relevant ontologies. Domain-specific resources, such as ARO, provide rich, well-curated representations tailored to antibiotic resistance, while more generic ontologies, such as SOSA and SIO, offer reusable conceptual frameworks that facilitate data representation and querying across different domains.

Despite these difficulties, the proposed knowledge graph demonstrates potential for partial federation, enabling cross-endpoint SPARQL queries across distributed data sources. One of the key contributions of our work lies in the design of a knowledge graph model that explicitly incorporates both spatial and temporal dimensions, which are essential for capturing the dynamics of microbiome and antibiotic resistance data. Furthermore, by integrating the concept of observation, our model enables fine-grained filtering and comparison of multi-modal data, particularly when evaluating gene predictions using quality metrics derived from bioinformatics analyses.

However, our knowledge graph faces some limitations when it comes to the cost of graph construction and maintenance, as it requires substantial domain expertise and continuous curation. In our case, however, the ABRomics platform mitigates this issue by relying on reproducible workflows that systematically capture tools, workflow parameters, and outputs, producing structured antibiotic reports that can be integrated into the knowledge graph automatically. Another limitation is the mandatory use of SPARQL to query the KG. Even though SPARQL complies with our interoperability objectives, respects W3C standards, and enables federated queries across distributed resources such as UniProt, it remains difficult for non-experts to write, hindering the adoption of interoperable KGs in general. To mitigate this risk, we paired the development of the KG with an API and a web application to hide the use of SPARQL under the hood, providing a smoother experience for non-experts using our KG. In the future, LLM-based approaches for translating natural language questions into SPARQL, as illustrated by the recent Text2SPARQL [53] initiative, are promising for lowering the technical barrier to entry when it comes to querying KGs with SPARQL.

In this paper, we demonstrate how knowledge graphs can be useful in the domain of antibiotic resistance, and more broadly, within the context of One Health approaches. Our main findings are that SOSA is particularly well-suited for describing detailed metadata about samples, as well as the results of bioinformatics analyses. Furthermore, SOSA allows us to easily combine multi-modal observations for biological samples collected at multiple time points, and geographical locations. Our modelling approach also reflects a common paradigm in biology, where measurements are generated through bioinformatics workflows analysing raw data from biological samples. As such, the proposed knowledge graph is not limited to the specific use cases presented here, but can be generalized to a wide range of applications. The same spatial and temporal dimensions that let us track resistance genes over time and across locations apply equally to microbiome dynamics and the surveillance of other microbial traits. More broadly, its capacity to link observations across samples, places, and time makes it a natural fit for One Health settings, where data must be integrated across human, animal, and environmental domains.

## Conclusion

In this work, we elicited data representation and reuse challenges in the field of AMR and One Health, and conducted a targeted survey of existing reference vocabularies and ontologies. Based on this survey and the community needs, we proposed an integrated knowledge model, implemented it using W3C standards, and validated it with real-life data and queries.

Our work highlights the diversity of biological questions at stake, reinforcing the need for flexible yet semantically robust data models. We showed that it was possible to build upon community-adopted domain ontologies within One Health frameworks, thus contributing to a broader FAIR ecosystem for life science data resources.

Developed and validated within the French ABRomics platform for AMR genomic surveillance, our modeling approach generalizes beyond its specific infrastructure by grounding the knowledge graph in W3C standards and community ontologies. This work aims to support clinicians, veterinarians, epidemiologists, and public health agencies by providing more interoperable views of antibiotic resistance determinants. It represents a first step towards the development of a tool that could assist national agencies in monitoring the spread of antibiotic resistance.

As future work, we aim to facilitate interoperability with Biolink-grounded knowledge graphs through SSSOM mappings. We also envisage the description of “wet lab” protocols [54] as part of the provenance metadata to facilitate the biological interpretation of bioinformatics analysis results. Another perspective is the extension of the environmental coverage of the knowledge graph to the atmosphere, a dynamic and understudied reservoir for the dissemination of ARGs: a recent study has demonstrated the presence of ARGs in clouds [55], highlighting the atmosphere’s role in the long-distance transport and potential spread of resistance mechanisms across ecosystems. Metagenomic data collected at the Puy de Dôme meteorological station, combining both cloud and clear atmosphere samples [56], provide a unique opportunity to investigate the diversity, abundance, and seasonal dynamics of ARGs in airborne microbial communities; these data already motivated the representation of temporal context and workflow-provided quality metrics in our model, and their integration will be a natural next step. Another future challenge will be to extend the current work to different types of soils, a key antimicrobial reservoir [57]. To complement fresh experimental results from AMR monitoring data analyses, we additionally aim to leverage LLM-based approaches to enrich our knowledge graph with insights extracted from state-of-the-art scientific articles. Finally, we aim to foster the adoption of the proposed model within larger communities, especially in the context of the ELIXIR European research infrastructure. This will pave the way towards scalable federations for AMR monitoring and the development of One Health approaches beyond organizational boundaries.

## Data availability

The ABRomics reports used alongside the RDF content of the created knowledge graph are available in Zenodo at https://doi.org/10.5281/zenodo.19095072.

## Code availability

The source code used to generate the knowledge graph from the ABRomics reports is publicly available on GitLab at https://gitlab.com/ifb-elixirfr/abromics/abromics-graph, on Github at https://github.com/Phloemus/ABRomics-Graph as well as saved on Software Heritage (SWHID: swh:1:dir:ae8f8a73fb4e73bab3eb83144d041249df61118e). The repository includes project documentation, input data, and the code responsible for transforming the data into a knowledge graph according to our model. It also contains the source code of web demonstration, available at https://abromics-kg.bird.glicid.fr/, which allows users to execute SPARQL queries corresponding to the competency questions defined for each of our use cases.

## Acknowledgments

We are grateful for all the contributions from the member of our ontology working group, especially: Pauline Barbet, Mariène Wan, Aaron Millan and Julie Lao.

## Author contributions

**Conceptualization**: BQ, HM, AG. **Methodology**: BQ, BB, AB, SC, HC, JH, PL, CM, MW, HM, AG. **Software**: BQ. **Data curation & Validation**: BQ, CM, SC, JH, BB. **Visualization**: BQ. **Supervision**: HM, AG. **Funding acquisition**: CM. **Writing – original draft**: BQ, HM, AG. **Writing review & editing**: BQ, BB, AB, SC, HC, JH, PL, CM, MW, HM, AG.

## 4 Supplementary material

**Fig 3.**
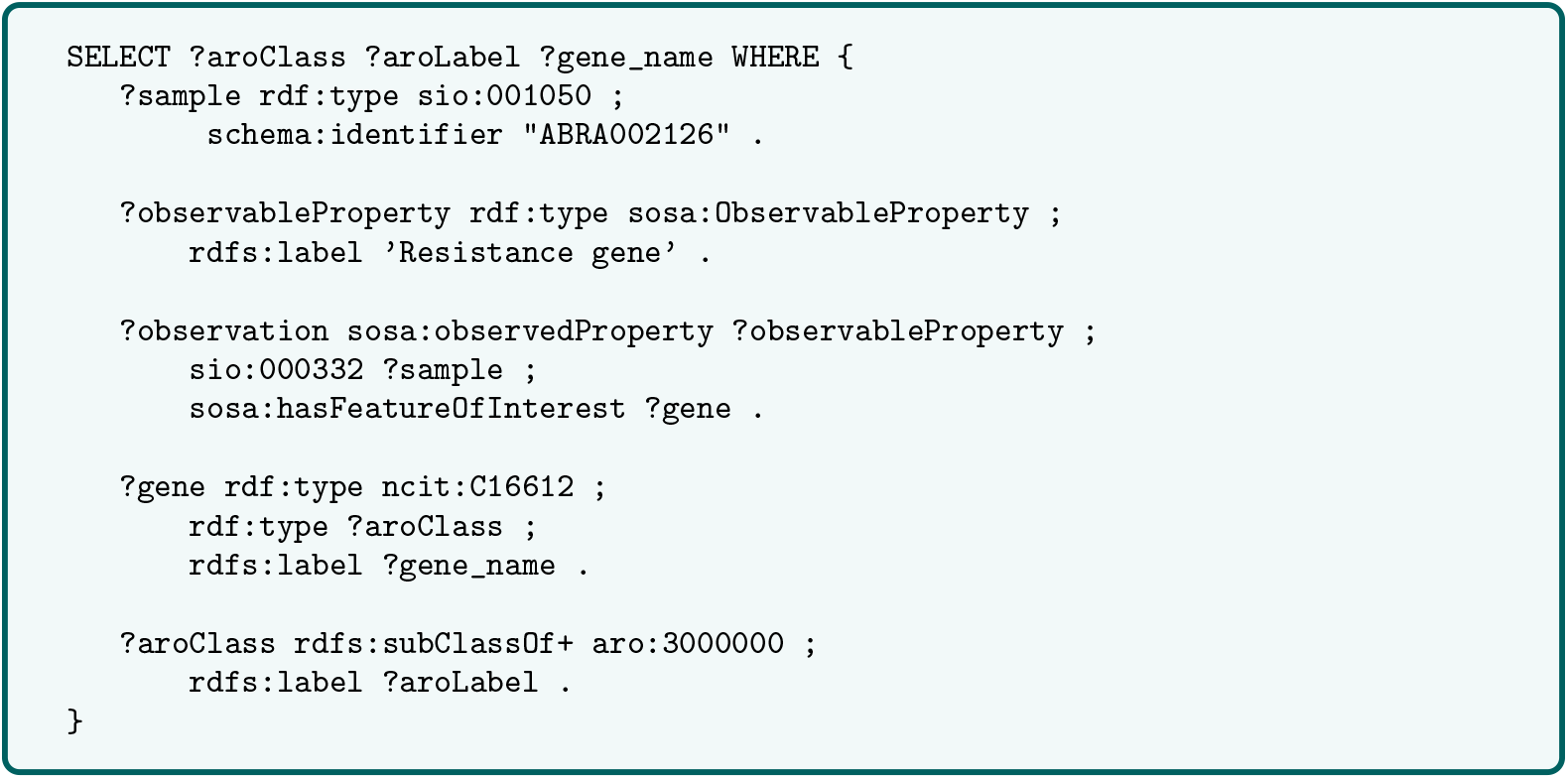
Q1: For a given biological sample (schema:identifier property), list all the ARGs (sub-classes of aro:3000000 “determinant of antibiotic resistance”) which are predicted by the analysis workflow.

**Fig 4.**
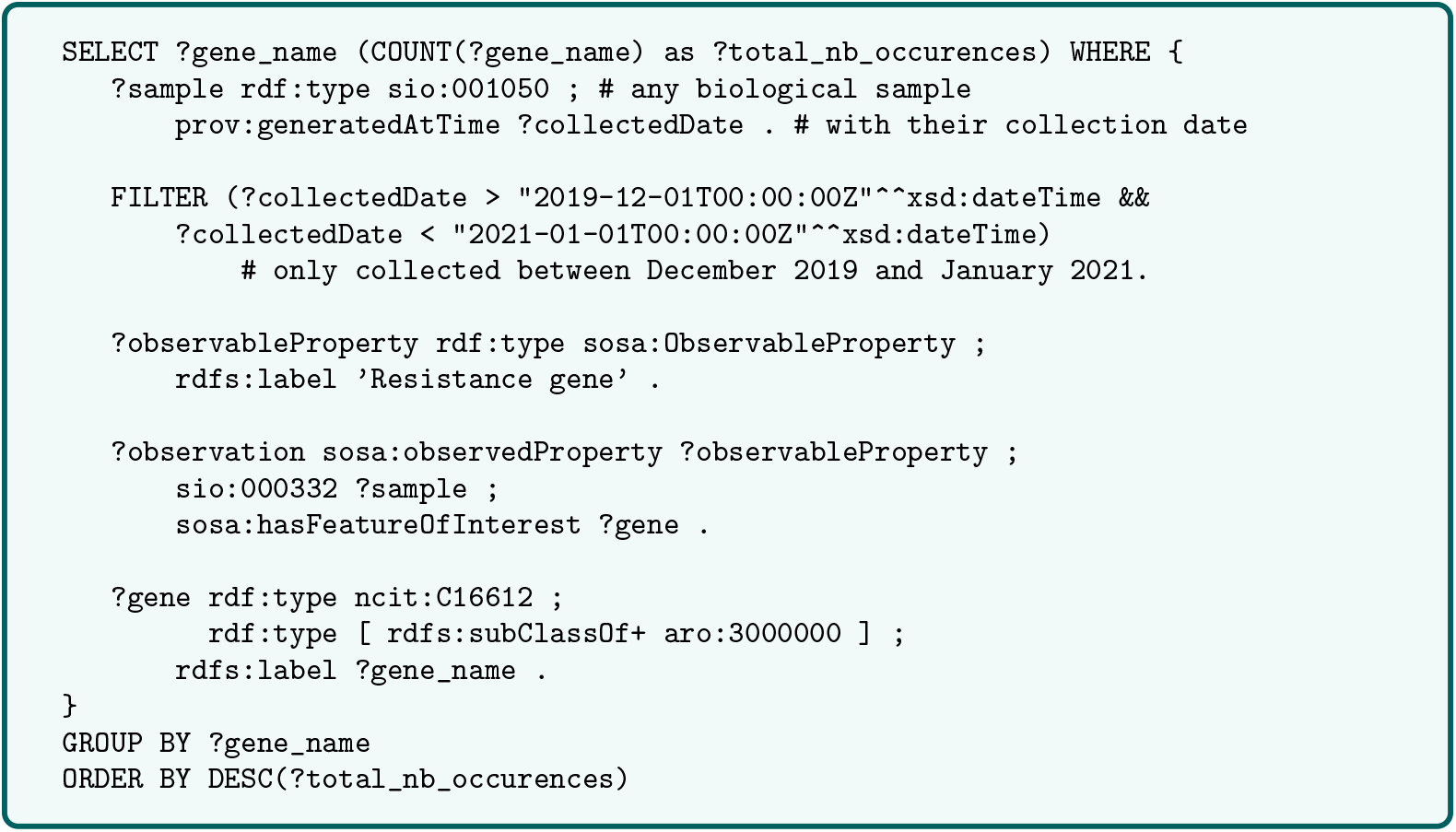
Q2: List all of the ARGs that are present in any sample collected between December 2019 and January 2021 (FILTER clause on the ?collectedDate variable).

**Fig 5.**
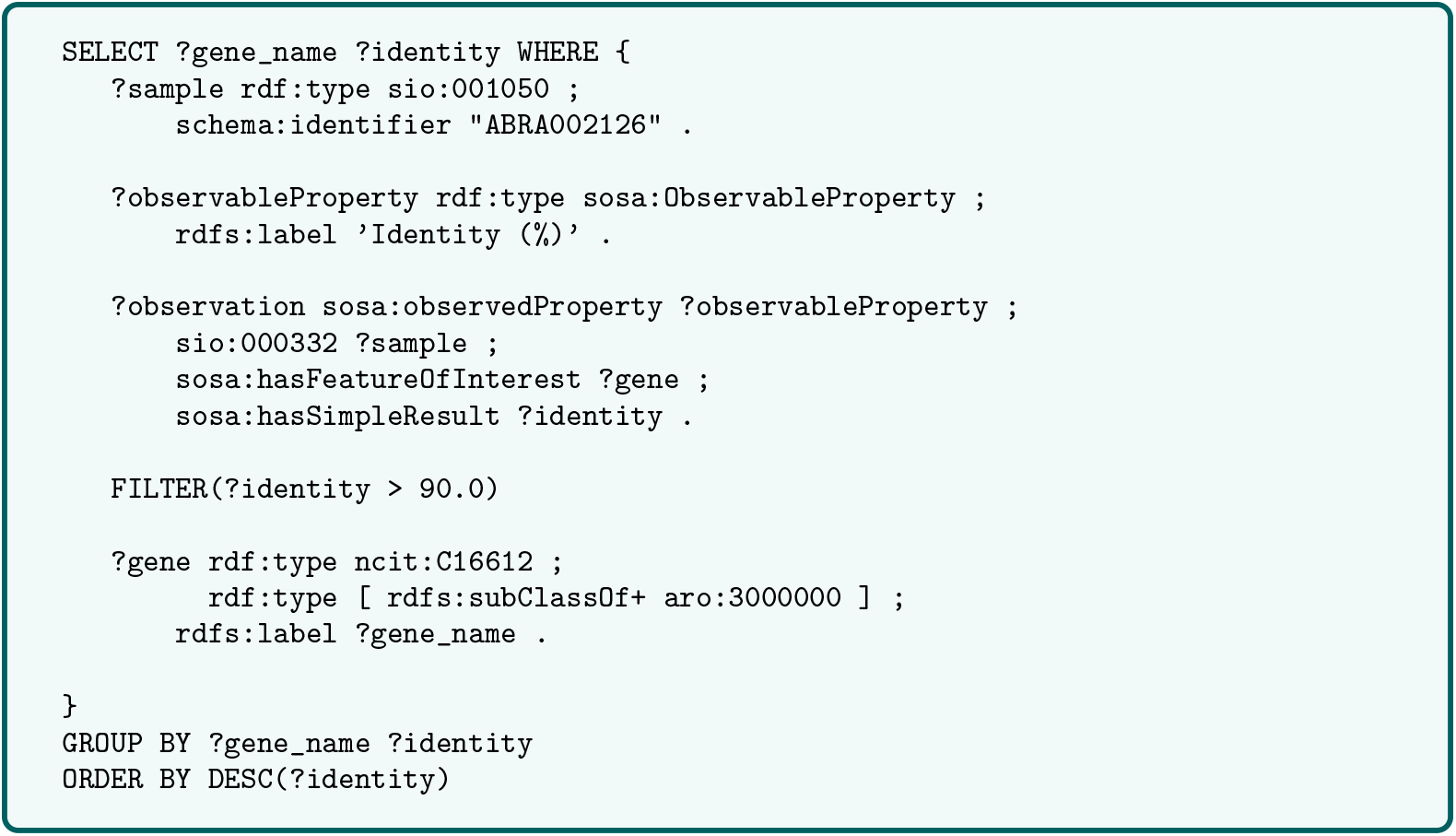
Q3: List all the ARGs from a specific sample and rank each ARG of the list according to their predicted percentage of identity compared to the sequence of reference. The FILTER clause allows to define a quality threshold to keep only the ARGs having at least 90% of predicted identity compared to their reference sequence.

**Fig 6.**
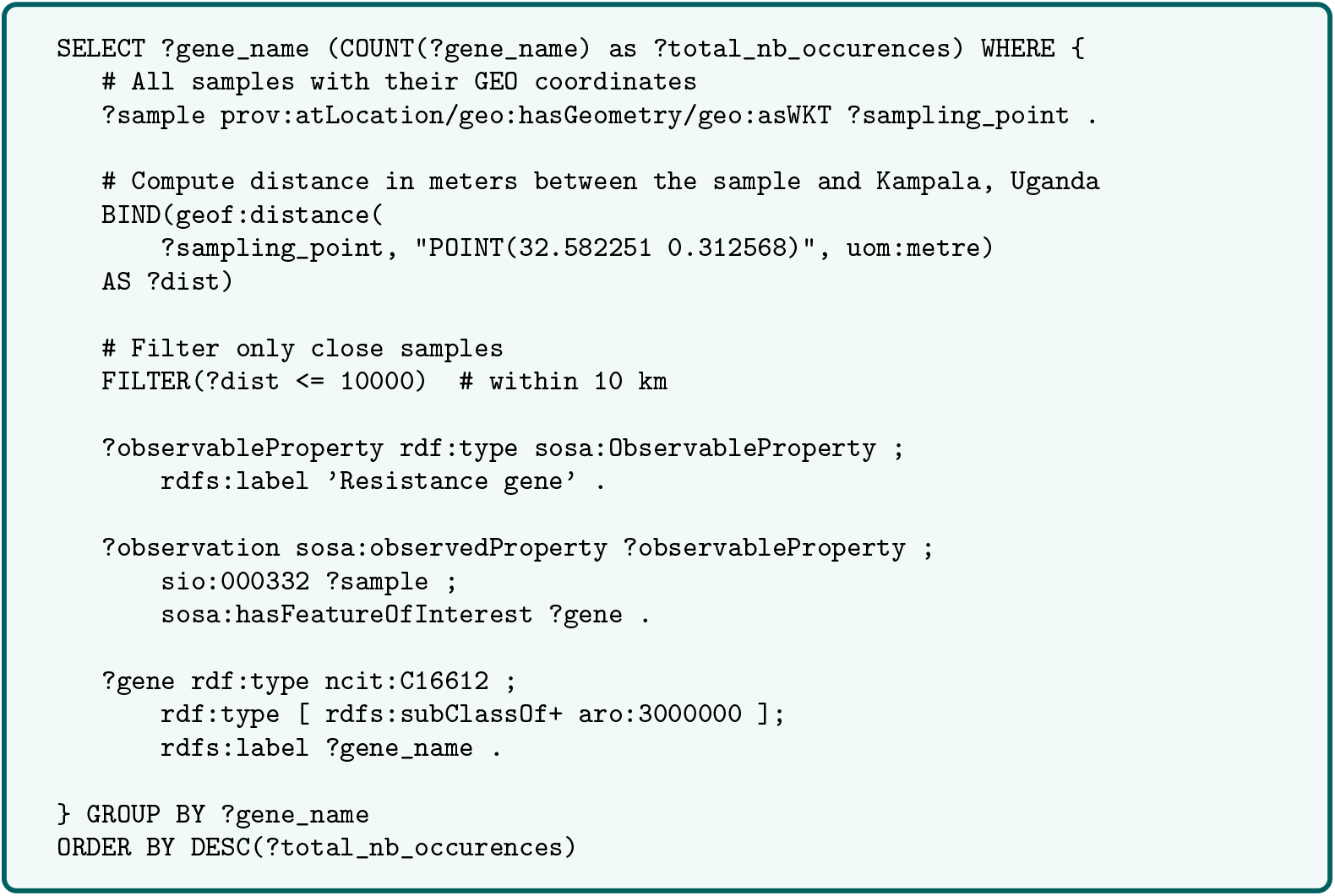
Q4: Define a geographical region of interest (ROI) as 10km around the city center of Kampala, Uganda. The geof:distance function provided by GeoSPARQL computes the distance between the center of the ROI and the location of the sample. It allows to only get the ARGs present within a 10km radius of the Kampala city center.

**Fig 7.**
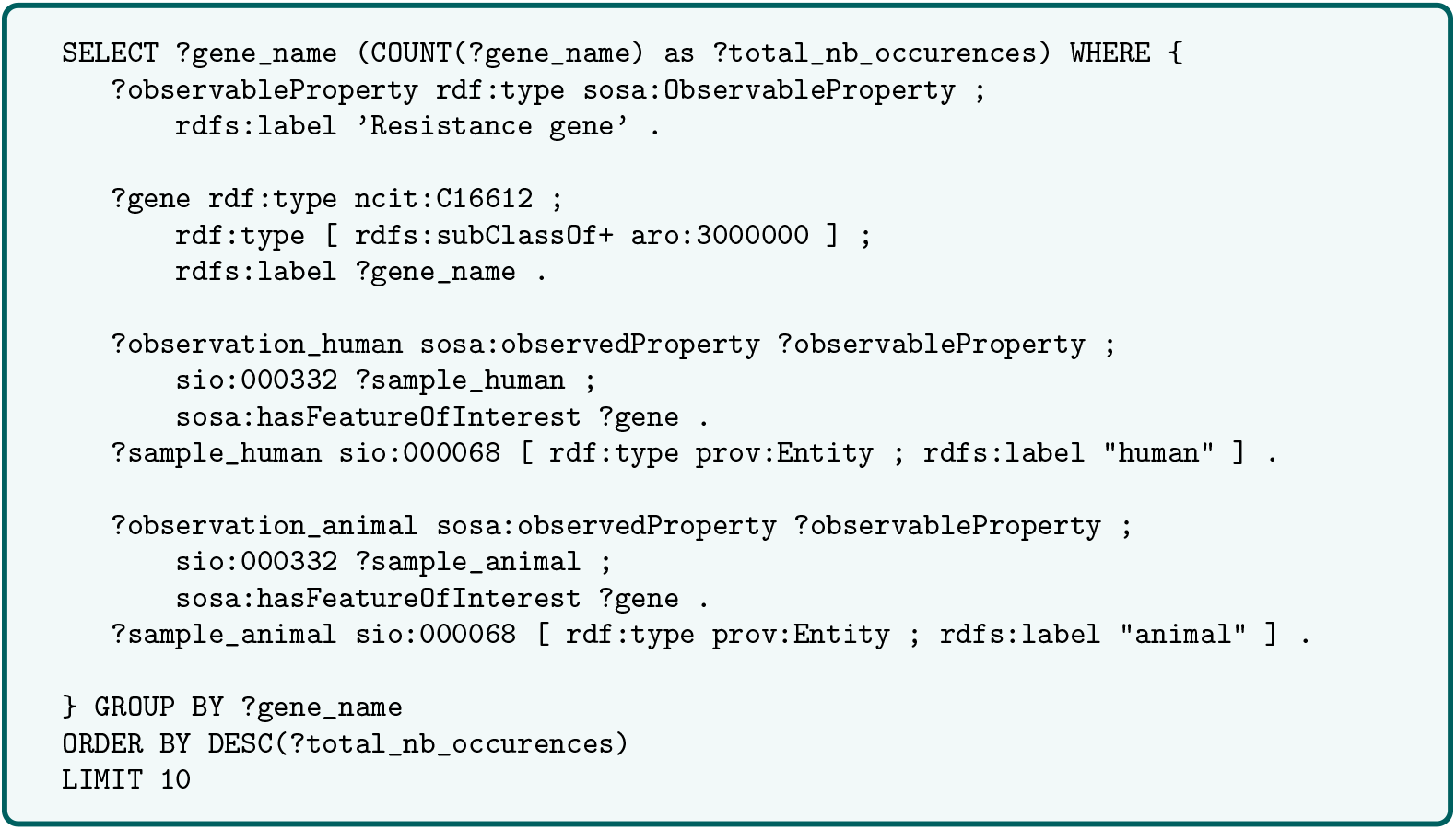
Q5: Filter all ARGs present in at least human and animal reservoirs. This is possible through the implicit joins on the ?gene variable between the two triple patterns *{*?observation_human sosa:hasFeatureOfInterest ?gene*}* and *{*?observation_animal sosa:hasFeatureOfInterest ?gene*}*.

**Fig 8.**
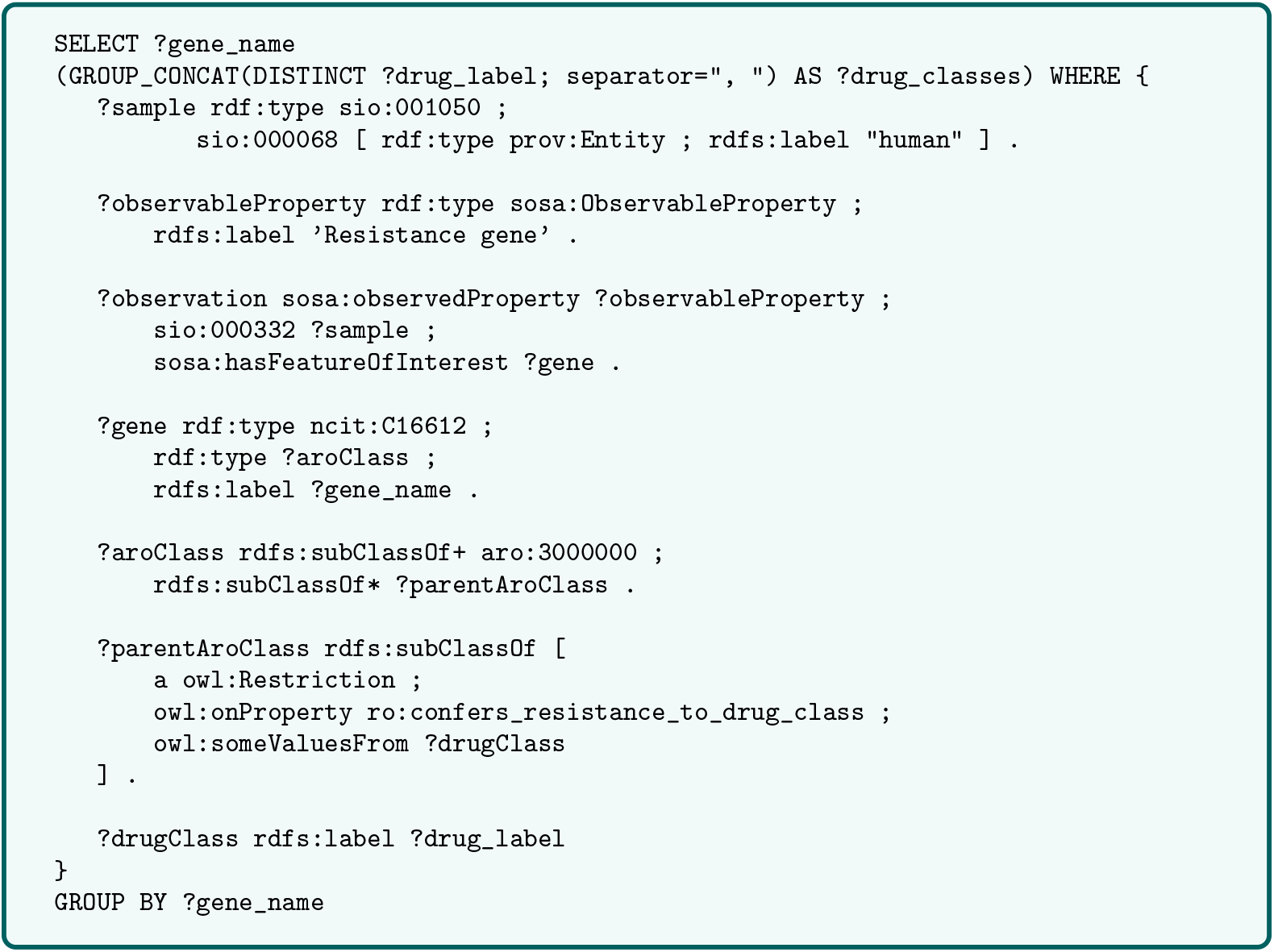
Q6: List all the ARGs present in the human reservoir as well as their parent class from the ARO ontology (rdfs:subClassOf property). The use of the ro:confers_resistance_to_drug_class property allows to get the list of all the predicted inefficient antibiotics, provided by the ARO ontology.

**Fig 9.**
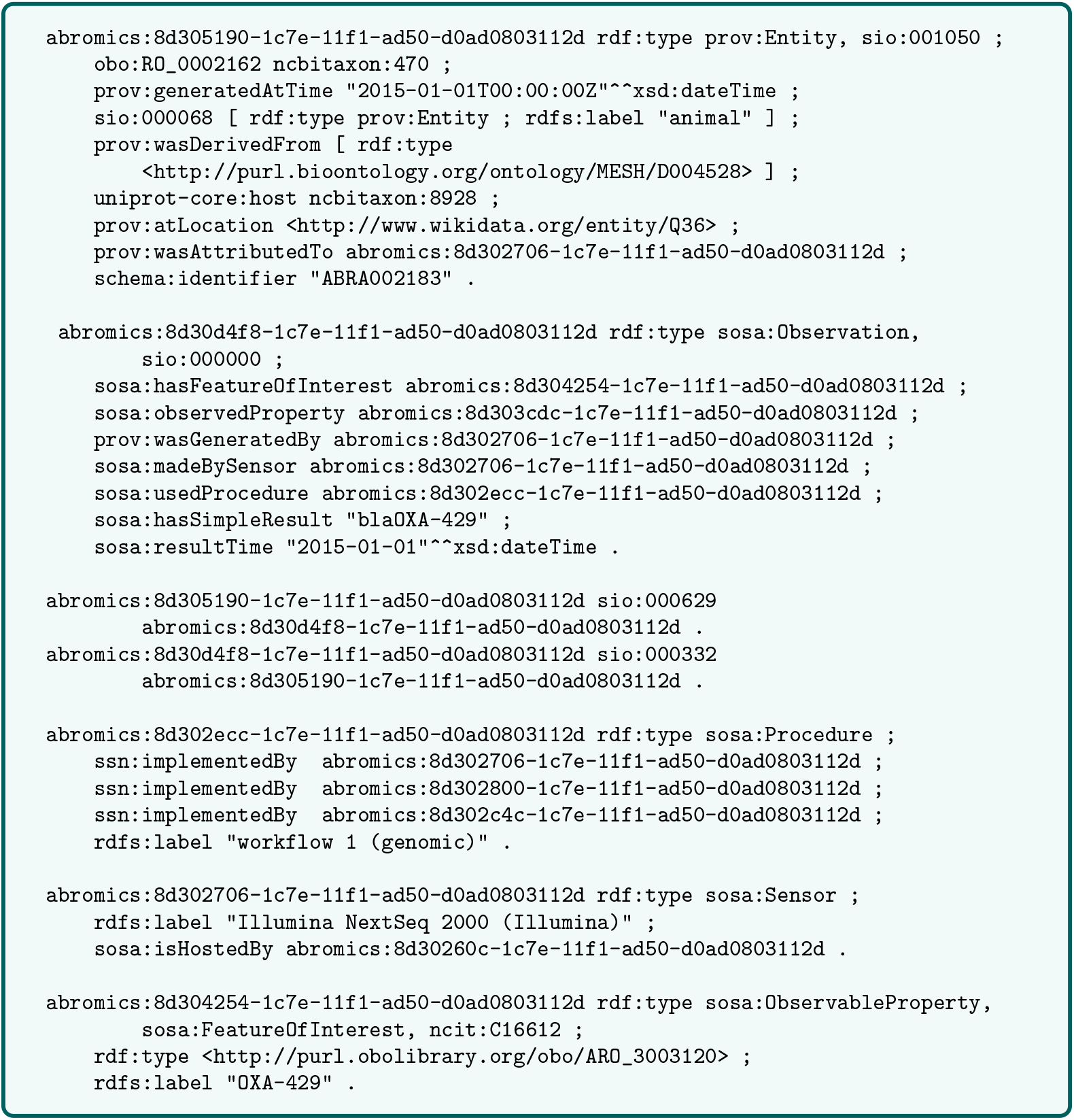
Example of RDF data following the proposed knowledge model. The sample ABRA002183, an *Acinetobacter baumannii* isolate from white stork faeces collected in Poland in 2015, is linked to a SOSA observation produced by the ABRomics genomic workflow, which reports the detection of the resistance gene *bla*_OXA-429_.

**Table 3.** Generic ontologies reviewed by the consortium.

| Metadata |  |  |  | Completeness |  |  | Maturity |  |  |  | Accuracy | Clarity | Adaptability |
| Short name | Full name | Used in the KG | Domain | Scope | Nb of classes | Nb of proper-ties | Reference paper | Last release date | Is main-tained | Is a standard | Aim | Expressiveness | Interoperability |
|---|---|---|---|---|---|---|---|---|---|---|---|---|---|
| SOSA | Sensor, Observation, Sample, and Actuator | X | generic | observations, samples, measures | 13 (core) | 23 (core) | [8] | 2017-12 | yes | Recommended as standard | Represent measures in sensor networks | Many terms match CQs: Observation, ObservationProp-erty | mapping possible with RO and PROV-O |
| PROV-O | Provenance Ontology | X | generic | entity, agent, location | 3 (core) | 9 (core) | [36] | 2013-04 | yes | Recommended as standard | Describe data provenance, activities and responsible agents | Many relevant terms for CQs: Entity, Agent, atLocation | possible mapping with SOSA, BFO, RO |
| RDF Data Cube | Resource Description Framework Data Cube |  | generic | Dataset, Measure, Dimension | 15 | 21 | [58] | 2014-01 | yes | Recommended as standard | Represent multidimensional statistical datasets and observations | Many relevent terms for CQs: Dimension, Measure, Dataset | Difficult to integrate other ontologies, no direct mappings |
| Schema.org | Schema.org | X | generic | Dataset | 823 | 1529 | [59] | 2024-02 | yes | Reused | Describes structured information about entities, organizations, events and datasets on the Web | Not many reusable terms: Dataset, DataCatalog | No major class reusable, mapping possible with DCT and PROV-O |
| RO | Relation Ontology | X | generic | regulates, partici-pates_in | 59 | 706 | [60] | 2026-01 | yes | Reused | Provide standardized biological relations between entities | Many relevant generic terms for CQs: regulates, participates_in, is_about | High compatibility with BFO |
| GeoSPARQL | GeoSPARQL | X | generic | asGeometry, distance | 61 | 52 | [61] | 2012-09 | unknown | Reused | Represent geospatial information | Not many terms reusable but allows geospatial queries | Compatible with SOSA and PROV-O |
| SIO | Semantic Science Integrated Ontology | X | generic | Sample, Gene | 1584 | 212 | [37] | 2023-03 | yes | Reused | Provide general scientific concepts and relations for describing scientific data and processes | Many relevant terms reusable in CQs: Sample, Gene | Overlaps with BFO and PROV-O but provide general scientific concepts |
| OBI | Ontology for Biomedical Investigations |  | Sample, Proto-col | generic | 5041 | 106 | [62] | 2024-01 | yes | Reused | Describe biomedical investigations, experimental processes and their outputs | Reuses relevant terms from BFO and RO | High compatibility with BFO and RO |
| DC-TERMS | Dublin Core Terms |  | Dataset, license | generic | 25 | 37 | [63] | 2017-09 | unknown | Production | Describe resources through general-purpose metadata | mainly generic properties (creator, contributor) | Explicit mapping between DCT and PROV-O |
| BFO | Basic Formal Ontology |  | Entity, Contin-uant, Oc-curent | generic | 35 | 0 | [64] | 2015-09 | yes | Recommended as standard | Provides a high-level ontological framework for scientific domains | No terms directly reusable in CQs, contains too high level terms (Entity, Continuant, Occurent) | Compatible with SOSA, OBI, RO and PROV-O |

**Table 4.** Clinical ontologies reviewed by the consortium.

| Metadata |  |  |  | Completeness |  |  | Maturity |  |  |  | Accuracy | Clarity | Adaptability |
| Short name | Full name | Used in the KG | Domain | Scope | Nb of classes | Nb of proper-ties | Reference paper | Last release date | Is main-tained | Is a standard | Aim | Expressiveness | Interoperability |
|---|---|---|---|---|---|---|---|---|---|---|---|---|---|
| SNOMED-CT | SNOMED Clinical Terms |  | clinical | Disease, Clinical finding, Specimen | 370141 | 246 | [51] | 2024-01 | yes | 4–Reused | Standardize clinical terminology for electronic health records and clinical data exchange | Many terms useful for hospital related CQs: Specimen, Disease, Clinical finding | Highly mapped with MeSH, NCIT, UBERON, MONDO |
| MeSH | Medical Subject Headings |  | clinical | Anatomy, Drug, Diagnostic | 353825 | 37 | [52] | 2024-01 | yes | 4–Reused | Index and organize biomedical literature and scientific information. | Many terms useful for hospital related CQs: Anatomy, Drug, Diagnostic | Highly mapped with NCIT, UBERON, MONDO and HPO |
| HPO (HP) | Human Phenotype Ontology |  | clinical | Phenotypic abnormality | 21909 | 3 | [39] | 2024-02 | yes | 4–Reused | Standardize the description of human phenotypic abnormalities and clinical features | Relevant for patient phenotype description: Phenotypic abnormality | Mapped with NCIT, MeSH, UBERON, MONDO |
| NCIT | National Cancer Institute Thesaurus | X | clinical | Genes, Disorders, Anatomy | 189260 | 96 | none | 2024-02 | yes | 4–Reused | Provide a comprehensive biomedical terminology, clinical care, biomedical research. | Very complete for description of clinical environment Genes, Disorders, Anatomy, Biological processes | Reference ontology, NCIT terms are directly reused in MeSH, HPO in SNOMED-CT |
| MONDO | Mondo Disease Ontology |  | clinical | Infectious disease | 27856 | 31 | [40] | 2024-02 | yes | 4–Reused | Harmonize disease definitions across different disease resources and terminologies | Many terms to asses patient infection | Highly mapped with NCIT, MeSH, |
| GENEPIO | Genetic Epidemiology Ontology |  | clinical | Specimen, Host, Sample | 9,160 | 59 | none | 2025-01 | yes | 4–Reused | Represent genomic, laboratory, clinical and epidemiological metadata for infectious disease surveillance and outbreak investigations | Many terms relevant in epidemiology | Reuse a lot of terms from other ontologies (NCIT, UBERON, ChEBI, FOODON) |
| UBERON | Uber Anatomy Ontology | X | clinical | Anatomical structure | 26361 | 319 | [38] | 2024-02 | yes | 4–Reused | Provide a standardized cross-species anatomical ontology representing organs, tissues and anatomical structures | Large dictionnary of terms to describe the proveance of the Sample: Organs, Blood | Refernce terms found in MeSH, GENEPIO, HPO comes from UBERON |
| HHEAR | Human Health Exposure Analysis Resource |  | clinical | Exposure | 46669 | 977 | [65] | 2024-02 | yes | 4–Reused | Harmonize exposure-related data across environmental health studies | Contain relevant concepts such as different kind of exposure (Biological, Chemical) | Mapped with SIO and OBI. High integration with CHEAR |
| CHEAR | Children’s Health Exposure Analysis Resource |  | clinical | Exposure | 14845 | 576 | none | 2019-09 | yes | 4–Reused | Supports the integration and analysis of environmental exposure data in children’s health research | Contain relevant concepts such as different kind of exposure (Biological, Chemical) | Mapped with SIO and OBI. High integration with HHEAR |

**Table 5.** Omics ontologies reviewed by the consortium.

| Metadata |  |  |  | Completeness |  |  | Maturity |  |  |  | Accuracy | Clarity | Adaptability |
| Short name | Full name | Used in the KG | Domain | Scope | Nb of classes | Nb of proper-ties | Reference paper | Last release date | Is main-tained | Is a standard | Aim | Expressiveness | Interoperability |
|---|---|---|---|---|---|---|---|---|---|---|---|---|---|
| ARO | Antibiotic Resistance Ontology | X | omics | Mecansim of resistance, Antibiotic, Resistance genes | 7170 | 12 | [21] | 2024-02 | yes | 4–Reused | Describe antibiotic resistance genes, mechanisms, antibiotics, targets and resistance phenotypes | Many relevant terms such as the mecanism of resistance, antibiotics, and resistance genes | Highly mapped with RO, ChEBI, NCIT and UBERON |
| ChEBI | Chemical Entities of Biological Interest Ontology |  | omics | Chemical substance, metabolite | 217368 | 10 | [22] | 2024-02 | yes | 4–Reused | Provide a structured vocabulary and ontology for chemical entities of biological interest | Many relevant terms to study the mecanisms of resistance with in a molecular level (Chemical substance, metabolite, Chemical groups) | Reference ontology for molecule with good links with GO serving as biological annotations |
| TYPON | Microbial Typing Ontology |  | omics | Microbial Isolate, Multi Locus Sequence Typing (MLST) | 44 | 46 | [66] | 2014-09 | unknown | 4–Reused | Describes microbial typing methods, particularly sequence-based typing | relevant terms for omics analysis (MLST, Allele, Sequence) | Highly mapped with SO, |
| SO | Sequence Types and Feature Ontology |  | omics | Sequence, Gene annotation | 2729 | 50 | [67] | 2023-09 | yes | 3–Production | Standardize the description and annotation of biological sequence features and sequence variants | Many relevant terms for sequence analysis (Exon, Intron) | Reference ontology in the domain of sequence annotation, terms reused in TYPON, EFO, GENEPIO and GO |
| GO | Gene Ontology |  | omics | Biological process | 51375 | 9 | [23] | 2024-01 | yes | 4–Reused | Describe the functions of genes and gene products across species | Many relevant terms that describe the Biological process induced by a Gene | Reference ontology for Biological processes and Molecular functions reused in SO, EFO, TYPON, ChEBI |
| VARIO | Variation Ontology |  | omics | DNA, RNA, Protein | 495 | 22 | [68] | 2020-09 | unknown | 4–Reused | Describe genetic variations and their effects at DNA, RNA and protein levels | Some relevant terms for CQs relying on sequence analysis (DNA, RNA, Protein) | Reuse terms in SO, GO and ChEBI |
| EFO | Experimental Factor Ontology |  | omics | Experimental factor, Ex-perimental conditions | 52410 | 70 | [69] | 2025-06 | yes | 4–Reused | Standardize experimental variables and study characteristics across biomedical and life-science datasets | doesn’t give more relevant terms than reference ontologies such as SO and GO | Reuse terms from SO and GO |

**Table 6.**
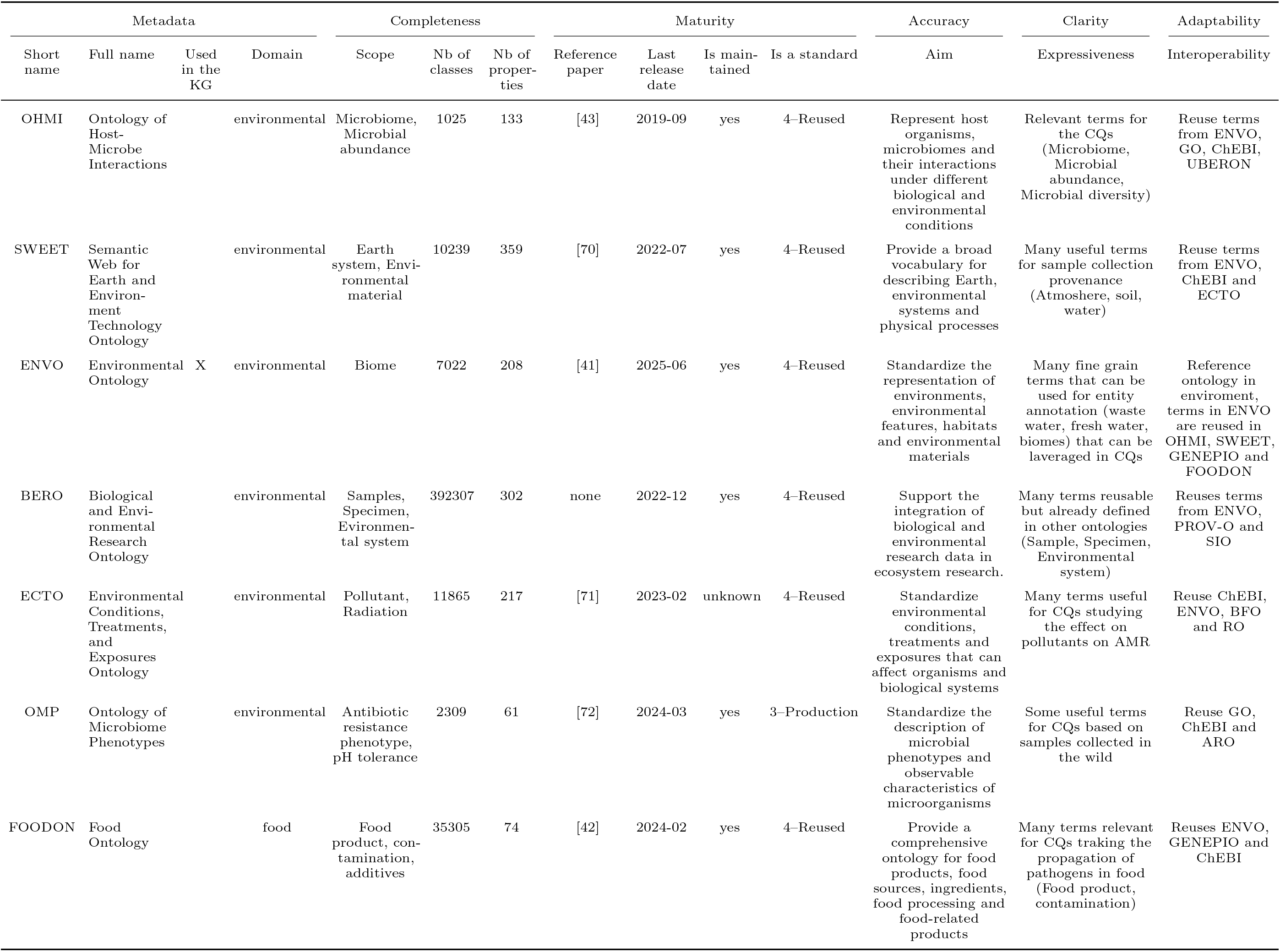
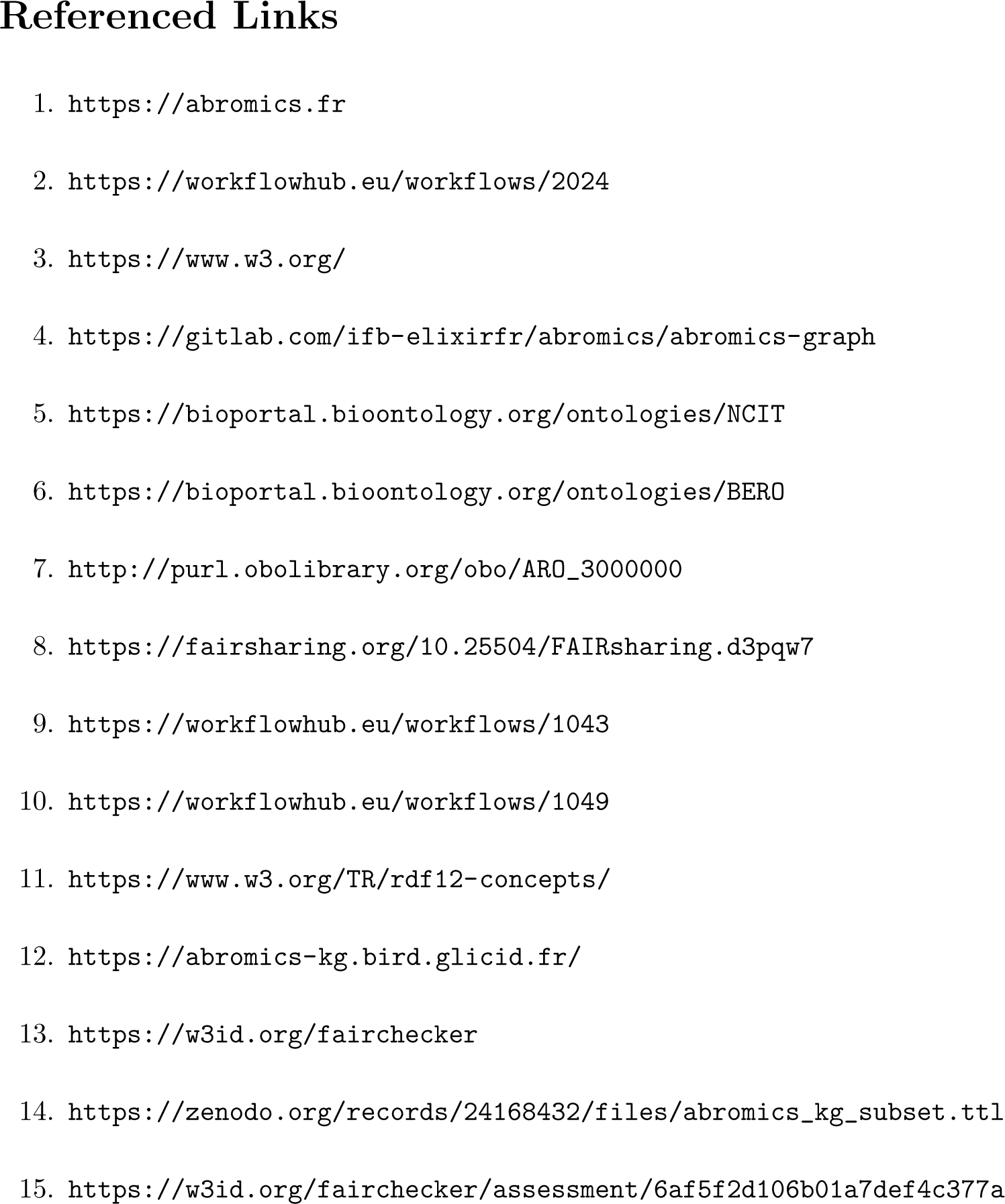
Environmental and food ontologies reviewed by the consortium.

